# Spatial measurements distinguish transport from nuclear import in a model of STAT5 signaling

**DOI:** 10.64898/2026.12.28.777061

**Authors:** Jie Deng, Xinyu Zhang, Xuchang Zhang, Xing Yang

## Abstract

Nuclear STAT5 accumulation depends on how many dimers reach the perinuclear region and how quickly they enter. We asked which measurements separate these mechanisms and which constrain upstream feedback. We simulated radial dimer motion in a spherical cell, conserving STAT5A and STAT5B separately. Under rapid mixing, weighting import by the predicted fraction of dimers near the nucleus reproduced the nuclear trajectory within 0.3%. In 90 trials with 5% noise and known diffusivity, adding a regional dimer concentration ratio to three bulk ratios reduced median absolute velocity error from 120 *µ*m/min (the search bound) to 2 *µ*m/min. Median nuclear trajectory error remained 1.19%. Bulk fits recovered the direction of motion in only 29 of 60 moving cases, versus all 60 with the regional ratio. Compensating kinetic changes preserved receptor and inhibitor trajectory shapes but changed their amplitudes substantially. For two specified, equally probable receptor models sharing a known initial state, adding a phosphorylation measurement at 2 min with 5% noise increased correct discrimination from 55.6% to 97.4%. A calibrated inhibitor measurement with 20% noise raised discrimination of a feedback alternative from 51.4% to 96.0%. In these simulations, sampling location, time and molecular target determined which mechanisms an experiment could distinguish.

## Introduction

A time course of phosphorylation of signal transducer and activator of transcription 5 (STAT5) can reveal how a cell responds to a cytokine. Interpreting that time course requires a link between the biochemical species detected by an assay and the process of interest. For example, a measurement of the fraction of phosphorylated STAT5A in the cytoplasm may track the response to a stimulus without recording the abundance of dimers close to the nucleus. That local abundance matters if the rate of nuclear uptake depends on how many dimers are available for entry.

Several features of STAT5 signaling make this distinction experimentally relevant. Time-resolved measurements and kinetic modeling have linked erythropoietin receptor activation to STAT5 cycling between nucleus and cytoplasm [1]. Quantitative mass spectrometry has helped resolve isoform-specific phosphorylation and dimerization of STAT5A and STAT5B [2]. Imaging and mutational analyses have shown that STAT5A shuttles continuously between nucleus and cytoplasm, that it is imported in both unphosphorylated and phosphorylated forms and that phosphorylated STAT5A accumulates in the nucleus through retention by DNA binding [3]. Feedback adds a second source of ambiguity. In erythroid progenitor cells, the feedback regulators cytokine-inducible SH2-containing protein (CIS) and suppressor of cytokine signaling 3 (SOCS3) contribute differently to inhibition of signaling through Janus kinase 2 (JAK2) and STAT5 across ligand concentrations [4].

Spatial gradients in signaling systems depend on the balance of reaction and transport [5]. One approximation treats a localized reaction as uniform and scales its rate by the fraction of the cell in which the reaction occurs. For nuclear import, the relevant question is whether the fraction of dimers in the import region matches its volume fraction. Rapid diffusion relative to reaction alone does not settle the question if dimers also move preferentially in one direction.

A prediction can be tightly constrained [6] even when several combinations of parameters fit almost equally well [7], and prediction profile likelihoods can assess such predictions without requiring identifiable parameters [8]. Conversely, a strong correlation does not establish agreement [9]: two hidden time courses can be strongly correlated while differing in magnitude. Experimental design offers a way to address both problems by choosing measurements that are most informative about the parameters or predictions of interest [10]. Recent work has used parameter identifiability to select a minimally sufficient set of observations [11] and Bayesian design to choose biochemical measurements that reduce prediction uncertainty [12]. In a spatial signaling pathway, a further choice arises. An investigator could measure the same molecular species earlier, resolve its distribution within the cell or measure a different species. These choices can have different consequences for inferring transport and feedback.

This work extends an earlier, unpublished study of the same model by the present authors (J. Deng, X. Zhang, X. Zhang and X. Yang). That study developed a multi-stage physics-informed neural network for reaction–diffusion models and applied it to simulated trajectories of a STAT5 model based on that of Boehm et al. [2], extended with receptor activity and a feedback inhibitor. In a separate test, a neural-network fit to three ratio observables did not recover the withheld receptor and inhibitor trajectories. A three-dimensional simulation of a cell with nuclear and cytoplasmic compartments also showed that, without directed motion, a two-compartment model with rescaled rates reproduced the spatial solution.

We examined three questions in a synthetic STAT5 system. When does a compartment model reproduce a spatial model of nuclear uptake? Can bulk ratios separate directed motion from local entry? Which additional observations detect changes in receptor activation or in feedback that leave the bulk ratios nearly unchanged? A final control asked whether accurate interpolation near a stable equilibrium constrains predictions beyond the observed interval. We treated radial motion as an imposed perturbation. This approach tests what could be inferred if such motion were present. It provides no estimate of intracellular velocity in a particular cell type.

## Results

### Directed motion changes the fraction of dimers available for import

We represented the cytoplasm as a spherical layer between the nucleus and cell surface. STAT5A and STAT5B monomers formed phosphorylated AA, AB and BB dimers in an outer region. Each dimer could diffuse, drift radially and enter the nucleus from an inner region (Fig. 1a). We use positive velocity for outward motion. Loss of a nuclear dimer returned its two constituent monomers to the cytoplasm. This construction preserved the total amount of each isoform separately. Supplementary Tables S1 and S2 list the coefficients and the convergence of the radial solver.

**Figure 1.**
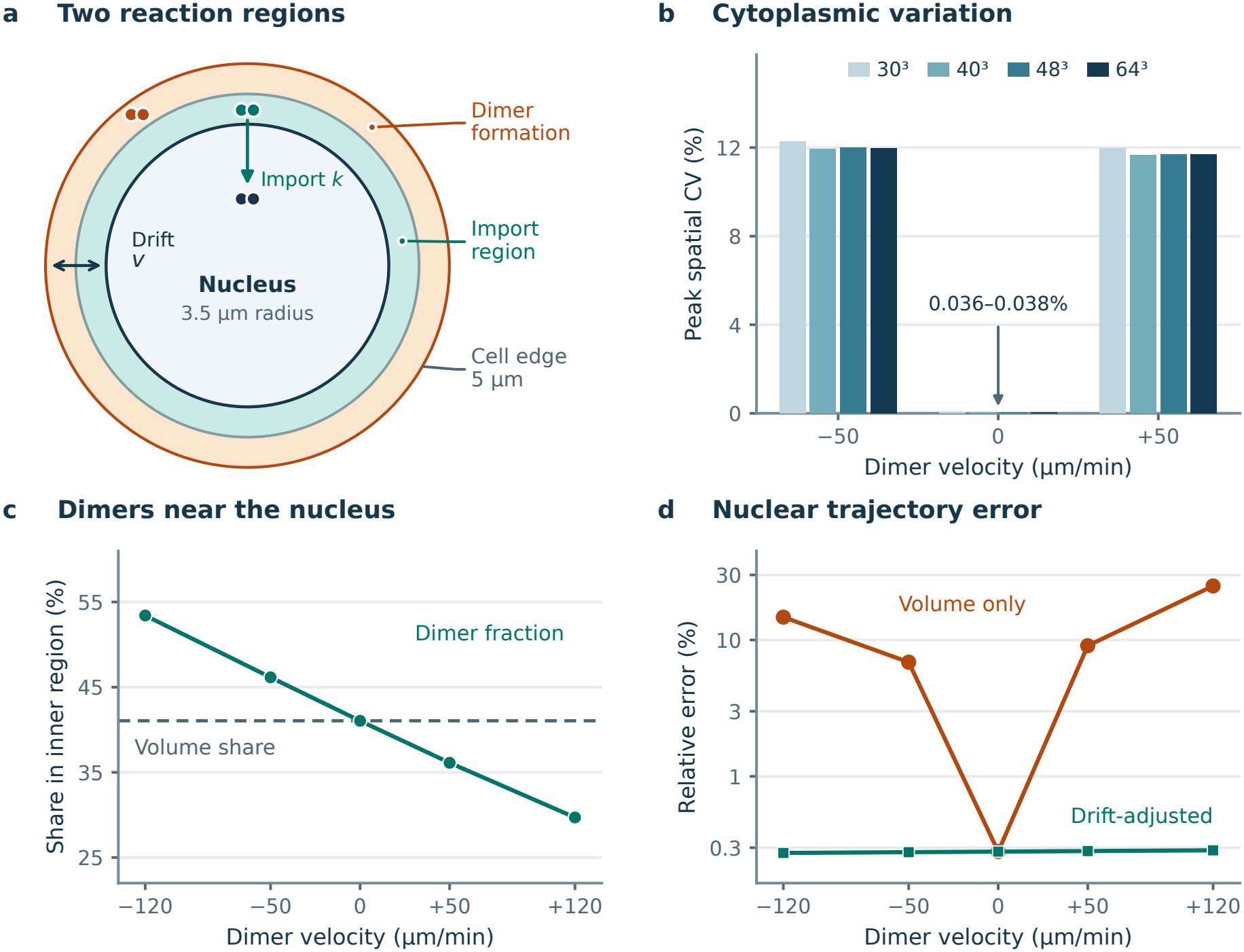
Dimer location determines how well a compartment model predicts nuclear uptake. (**a**) Cross-section of the model cell. The double-headed arrow indicates the two possible directions of drift, and the vertical arrow indicates nuclear import. The entry rate *k* acts throughout the inner region. (**b**) Largest spatial coefficient of variation (CV) among six mobile cytoplasmic species at 4 min intervals. Four Cartesian grids use the same 0.05 min step. (**c**) Share of the cytoplasmic dimer pool in the inner region at 240 min. The dashed line shows its volume share. (**d**) Relative trajectory error in summed nuclear dimers over the 241 integer minutes from 0 to 240. The two approximations differ in how they calculate the fraction available for import. The common floor near 0.28% reflects the 0.01 min step of the split Cartesian solver. Panels c and d use a 48^3^ grid and a 0.01 min step. Simulations use *k* = 0.107 per minute and dimer diffusivity *D* = 180 *µ*m^2^/min.

At zero drift, our Cartesian solver reproduced all 32 summary values recorded for the three-dimensional cell simulation of the earlier study, such as coefficients of variation, half-times and compartment-reduction errors, within absolute tolerances of 10^−7^ to 2 × 10^−5^ (Supplementary Data 1). The reference import rate, *k* = 0.107 per minute, is close in value to the whole-cell nuclear import and export rates estimated by Swameye et al. [1], although here it acts only in the inner region (Methods). At this rate, diffusion across the cytoplasmic layer of thickness *L* = 1.5 *µ*m was rapid relative to entry. With zero drift the largest spatial coefficient of variation across mobile species at 4 min intervals was 0.036–0.038% on four Cartesian grids. Imposing either inward or outward drift of magnitude 50 *µ*m/min raised this statistic to 11.7–12.3% (Fig. 1b). Grid refinement preserved the gradient. With dimer diffusivity *D* = 180 *µ*m^2^/min, the ratio of the diffusion time scale to the import time scale, *kL*^2^*/D*, remained 0.00134 throughout. The signed ratio of advective to diffusive transport, *vL/D*, where *v* is the radial drift velocity, changed from zero to approximately −0.42 or +0.42.

The inner region occupied 41.1% of the cytoplasm on the 48^3^ grid. At 240 min it contained 46.2% of the cytoplasmic dimers with inward drift and 36.1% with outward drift at 50 *µ*m/min (Fig. 1c). Weighting import solely by regional volume gave errors of 6.88% and 9.08%, respectively, in the nuclear trajectory (7.06% and 8.70% with a coupled radial solver; Supplementary Table S3). The spatial model reached half its peak nuclear amount 0.254 min earlier than this approximation under inward drift and 0.270 min later under outward drift.

For a passive dimer with zero net flux, the radial concentration is proportional to exp(*vr/D*). We used this distribution to calculate the fraction *f*_*v*_ of the pool available to enter the nucleus. Replacing the inner volume share with *f*_*v*_ reduced the nuclear trajectory error to 0.278% for inward drift and 0.283% for outward drift (Fig. 1d). At zero drift both approximations gave 0.281%. This common residual was dominated by the first-order time-stepping error of the split Cartesian solver: with a 0.05 min step instead of 0.01 min, the drift-adjusted errors were 1.35–1.38% on all four grids. A coupled adaptive radial solver without operator splitting gave errors below 0.014% for the adjusted model at all three velocities with the reference entry rates (Supplementary Table S3).

The drift-adjusted approximation has two limits. First, we decreased all diffusivities 1,000-fold, which raised *kL*^2^*/D* to 1.34, and used velocities of −0.12, 0 and 0.12 *µ*m/min, so that *vL/D* was −1, 0 or 1, as for *±*120 *µ*m/min at the reference diffusivity (the case shown in Fig. 1c,d). The adjusted errors were then 15.0–15.5% on the 30^3^ grid with a 0.05 min step. Molecules could react before approaching their passive distribution. Second, in a stress test with the fast-entry exchange coefficients of Supplementary Table S1, which combine extremely rapid homodimer import with slower heterodimer import and much slower export, the coupled radial solver gave relative errors above 98% for the small cytoplasmic AA pool and below 0.016% for summed nuclear dimers (Supplementary Table S3). Agreement on a compartment total can conceal a large error in a constituent species.

### Bulk ratios constrain effective uptake more closely than velocity

We next treated velocity *v* and local import *k* as unknowns. For this test we generated trajectories at *k* = 0.115 per minute and retained the other reaction coefficients. The synthetic measurements comprised two isoform-specific phosphorylation ratios and a ratio reporting the relative contribution of STAT5A to the detected signal. We fitted *k* at each of 61 candidate velocities. For a noise-free series generated at zero drift, the fitted rate increased from 0.0885 to 0.1585 per minute as the candidate velocity went from −120 to +120 *µ*m/min. The effective rate *kf*_*v*_, with *f*_*v*_ from the continuous expression in Methods, varied only from 0.047455 to 0.047461 per minute (Fig. 2a). The root mean squared log residual remained between 4.73 × 10^−6^ and 5.02 × 10^−6^ (Fig. 2b).

**Figure 2.**
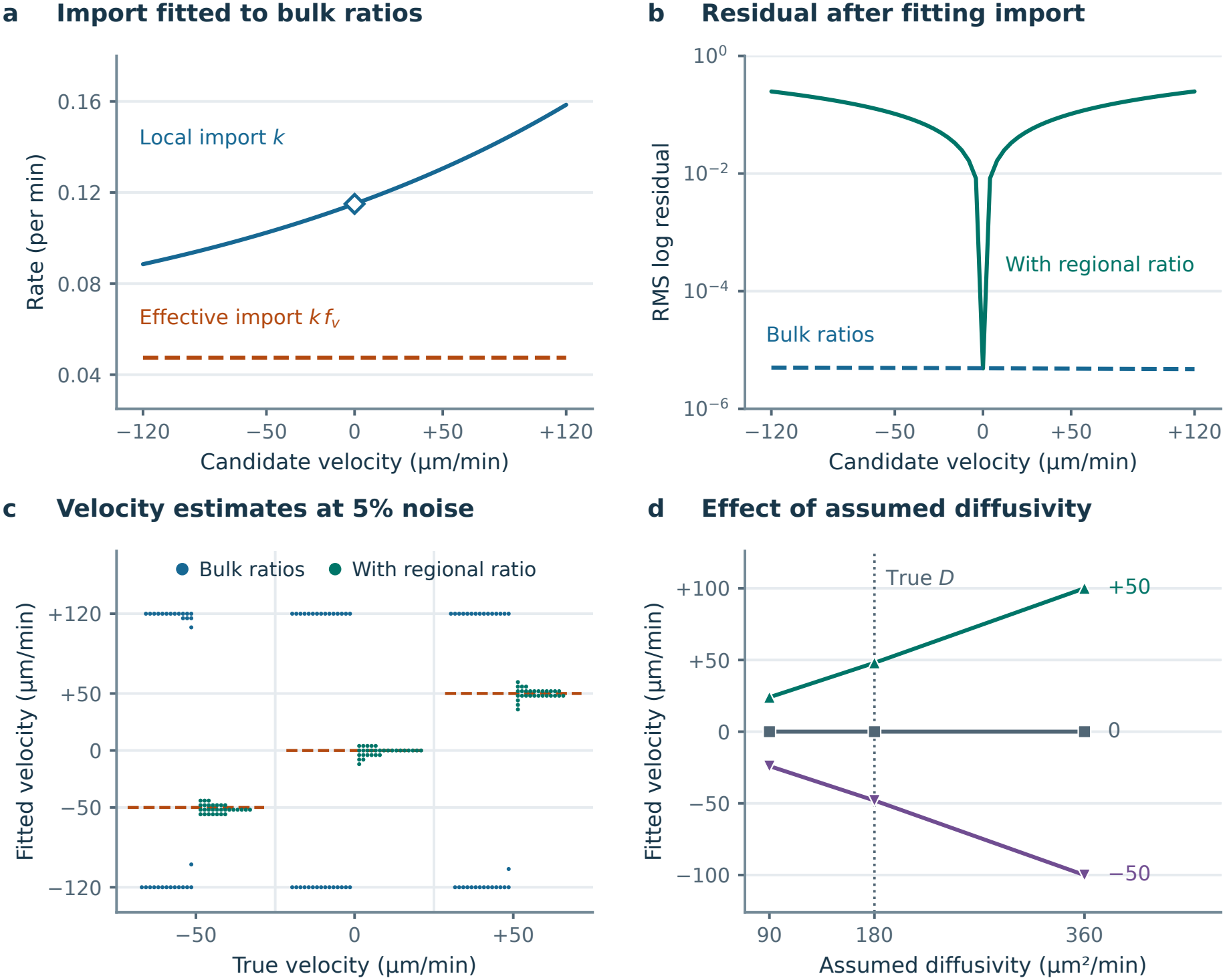
A regional concentration ratio separates dimer motion from local import when diffusivity is known. (**a**) Local import fitted to the three bulk ratios and the corresponding effective rate. The diamond marks the generating pair. (**b**) Root mean squared log residual after fitting import at each candidate velocity, using the bulk ratios alone (dashed) or with the regional ratio (solid). Panels a and b use the noise-free 40-time series generated at zero drift. (**c**) Paired fits at 5% noise. Each velocity group includes 30 data sets, ten for each sampling schedule. Within each group, the left and right point sets show fits to the bulk ratios alone and to the bulk ratios plus the regional ratio, respectively. Horizontal offsets separate repeated estimates. Dashes indicate true velocities. (**d**) Velocity estimates from fits including the regional ratio for clean 40-time series at three assumed diffusivities. Labels give true velocities in *µ*m/min. The dotted line marks the generating diffusivity.

The fourth measurement, the regional ratio, was the mean dimer concentration in the inner region divided by that in the outer region. It sharply narrowed the range of velocities giving a close fit. At 5% noise, fits to bulk ratios alone reached a velocity bound in 84 of 90 trials. Adding the regional ratio eliminated these boundary estimates (Fig. 2c). Median absolute velocity error fell from 120 to 2 *µ*m/min, with interquartile ranges of 70–170 and 2–4 *µ*m/min, respectively. Among 60 trials with nonzero drift, the two designs recovered the correct direction in 29 and 60 cases, respectively.

The improvement persisted when the regional ratio replaced the third bulk ratio, so that the number of measurements at each sampled time was unchanged. At 5% noise the median velocity error was again 2 *µ*m/min. Providing the true import rate and retaining only bulk measurements gave a median velocity error of 8 *µ*m/min. These controls indicate that the failure of bulk-only fits arises from the trade-off between dimer arrival and local entry, not from the number of measurements. Nevertheless, all three designs in Table 1, including a fit forced to zero velocity, predicted summed nuclear dimers with the same median error of 1.19% at 5% noise.

**Table 1.** Velocity and import errors can differ despite similar nuclear predictions. Errors are medians across nine clean data sets or 90 data sets per nonzero noise level. Velocity error is absolute error in *µ*m/min. Import error is absolute relative error. Nuclear error is the relative Euclidean error in the summed nuclear trajectory at nonsampled times. The last column counts fits at either velocity bound. The fixed-zero design fits import to the three bulk ratios with *v* = 0.

| Noise | Design | Velocity error | Import (%) | Nuclear (%) | At bound |
|---|---|---|---|---|---|
| 0% | Fixed zero | 50 | 11.92 | 0.00118 | 0 |
|  | Bulk | 70 | 21.44 | 0.00123 | 5 |
|  | Bulk and regional | 2 | 0.44 | 0.00119 | 0 |
| 5% | Fixed zero | 50 | 9.93 | 1.19 | 0 |
|  | Bulk | 120 | 28.67 | 1.19 | 84 |
|  | Bulk and regional | 2 | 1.99 | 1.19 | 0 |
| 20% | Fixed zero | 50 | 10.91 | 4.66 | 0 |
|  | Bulk | 120 | 29.86 | 4.66 | 78 |
|  | Bulk and regional | 6 | 6.64 | 4.66 | 0 |

The inferred velocity depended on the assumed diffusivity. For the clean 40-time series with a true outward velocity of 50 *µ*m/min, the fit including the regional measurement returned 24, 48 and 100 *µ*m/min at assumed diffusivities of 90, 180 and 360 *µ*m^2^/min, respectively. Inward motion gave the opposite signs (Fig. 2d). The regional ratio primarily constrains *v/D* in this regime. The fitted import rate remained between 0.1144 and 0.1155 per minute (true value 0.115) at all three assumed diffusivities.

Two controls clarify why the bulk-only velocity estimates were poor. First, when generation and fitting used the same numerical grid and the generating velocities were exactly among the candidates, all six clean fits recovered the true velocity. For bulk ratios alone, however, the adjacent candidate velocities left root mean squared log residuals of only 1.6–2.5×10^−8^, compared with 8.3 × 10^−3^ with the regional ratio. With a finer generating grid, small numerical differences could therefore determine the minimum of an almost flat profile. Second, a supervised neural estimator trained on independent simulated parameter pairs also benefited from the regional measurement. With 16 sampled times, its median velocity error fell from 37.38 to 0.47 *µ*m/min without added noise and from 43.11 to 3.53 *µ*m/min at 5% noise. At 20% noise its median nuclear error increased from 4.90% to 7.28% despite improved velocity estimates (Supplementary Table S4).

### Accurate hidden time courses can depend on fixing the receptor and feedback kinetics

In the two-parameter fit we supplied the coefficients governing active receptor–Janus kinase (JAK) complexes (RJ) and a suppressor of cytokine signaling (SOCS). We withheld both trajectories from the fit. All 189 bulk-only fits with free velocity had a mean correlation above 0.9994 with the two reference time courses, including when we excluded the shared initial state. At 5% noise the median errors in the amounts of RJ and SOCS at nonsampled times were 0.044% and 1.18%. Only 29 of these 90 fits recovered import within a factor of 1.25. Thus the hidden trajectories could be predicted accurately even when velocity and import were poorly recovered.

We next compared the reference with specified alternatives in which coefficients other than velocity and import differed. Doubling the induction rate of SOCS and halving its inhibition coefficient gave almost twice the inhibitor abundance while retaining a similar inhibitory effect. Across the tested import rates, velocities and sampling schedules, the relative SOCS error was 99.46–99.57% (Supplementary Table S5). The mean correlation exceeded 0.9985 and the normalized error in the three ratios was below 0.00091.

A second alternative decreased the receptor activation rate and increased the deactivation rate while preserving their sum. Increasing the dimer formation coefficients compensated for the resulting loss of receptor activity. Combining both alternatives yielded bulk trajectories that were difficult to distinguish visually (Fig. 3a). With 16 sampled times, the RJ and SOCS amount errors at nonsampled times were approximately 40% and 100% despite a mean correlation above 0.996 (Fig. 3b,c). All alternatives retained the initial state, transport coefficients and isoform totals.

**Figure 3.**
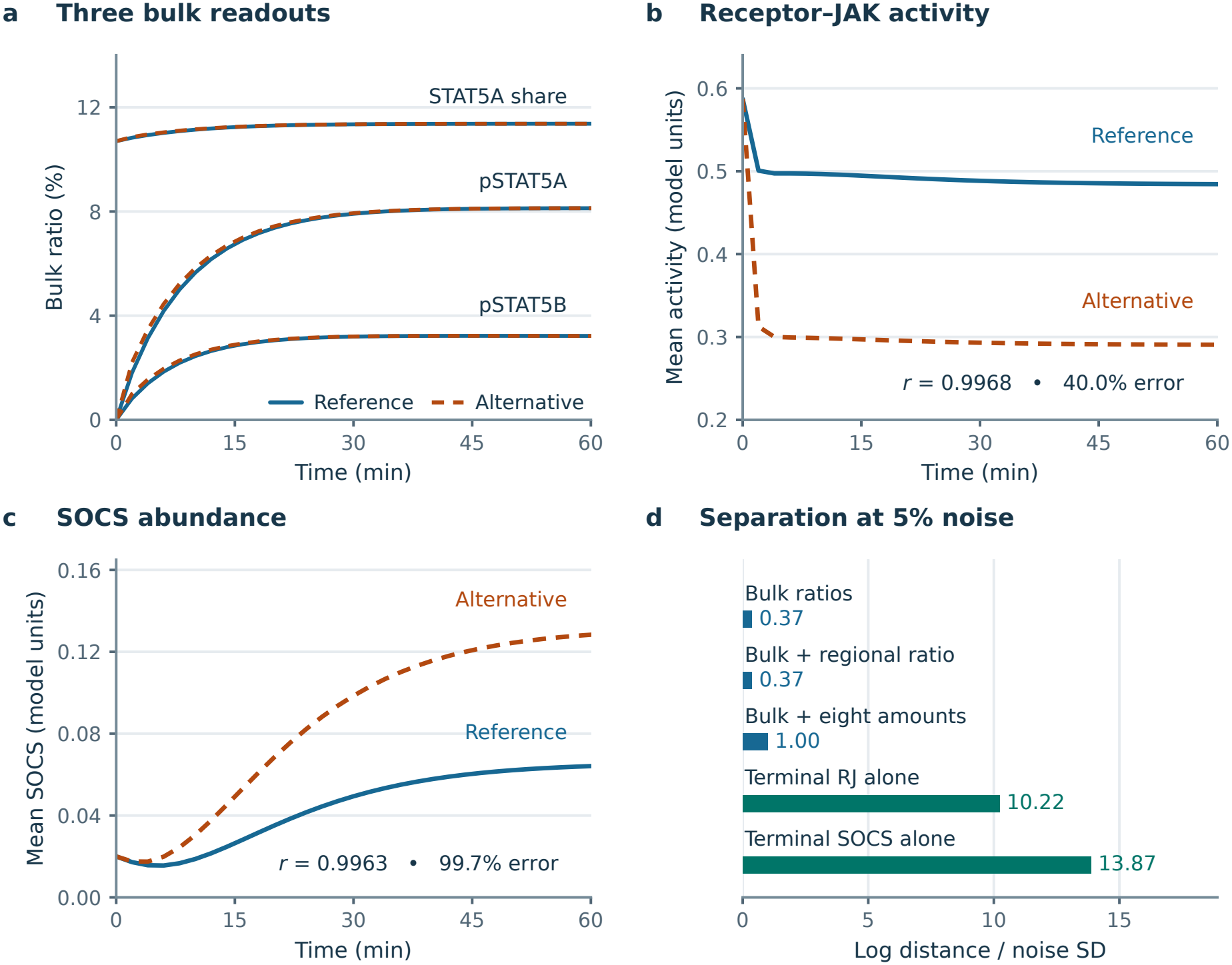
Compensating changes in reaction rates can preserve the measured ratios while changing hidden amounts. (**a**) Predicted bulk ratios. (**b**) Mean receptor–JAK (RJ) activity. (**c**) Mean suppressor of cytokine signaling (SOCS) abundance. The reference and joint alternative both use *v* = 50 *µ*m/min and *k* = 0.115 per minute. Curves show the first 60 min at 2 min intervals. Correlations use 16 sampled times over 240 min. Relative errors use all nonsampled times. (**d**) Distance between the two log measurement vectors in units of the log-noise standard deviation (SD) at 5% noise. The first three comparisons include all positive sampled times. The eight amounts comprise two cytoplasmic monomer pools and the three dimer pools in each compartment. The last two use one direct measurement at 240 min without the bulk ratios.

Adding the regional ratio did little to resolve the joint alternative (Fig. 3d). An independent measurement of the absolute RJ or SOCS level would distinguish the joint alternative from the reference more readily at the same relative precision. A local sensitivity analysis showed that adding absolute STAT5 measurements narrowed the spread of the leading eigenvalues of the Fisher information matrix. With 15 kinetic coefficients and velocity free, the ratio of the largest to the 13th eigenvalue was approximately 10^12^ for the three ratios alone. Adding eight absolute STAT5 amounts at each sampled time brought this span below 4.6 × 10^7^. We restricted this comparison to the 13 leading eigenvalues that were numerically stable in all designs (Supplementary Table S6). With the amounts, the 14th and 15th eigenvalues were also stable, but the largest exceeded them by factors of 1.8–1.9 × 10^9^ and 4.7–5.7 × 10^11^, so some parameter combinations remained weakly constrained. This comparison assumes that the amounts are calibrated; with an unknown scale factor for each amount, only their relative changes over time would be informative.

### Sampling earlier helps distinguish the receptor alternative

To assess which measurements would resolve the ambiguity, we asked how often an ideal decision rule could distinguish two specified trajectories with equal prior probabilities. The rule knew the parameters of both models. We compared each alternative separately with the reference. With three bulk ratios sampled at 16 times and 5% noise, the probability of choosing correctly was 55–56% for the receptor alternative and about 51% for the SOCS alternative (Table 2). Measuring the regional ratio at every positive time changed those probabilities by less than 0.001 percentage point.

**Table 2.**
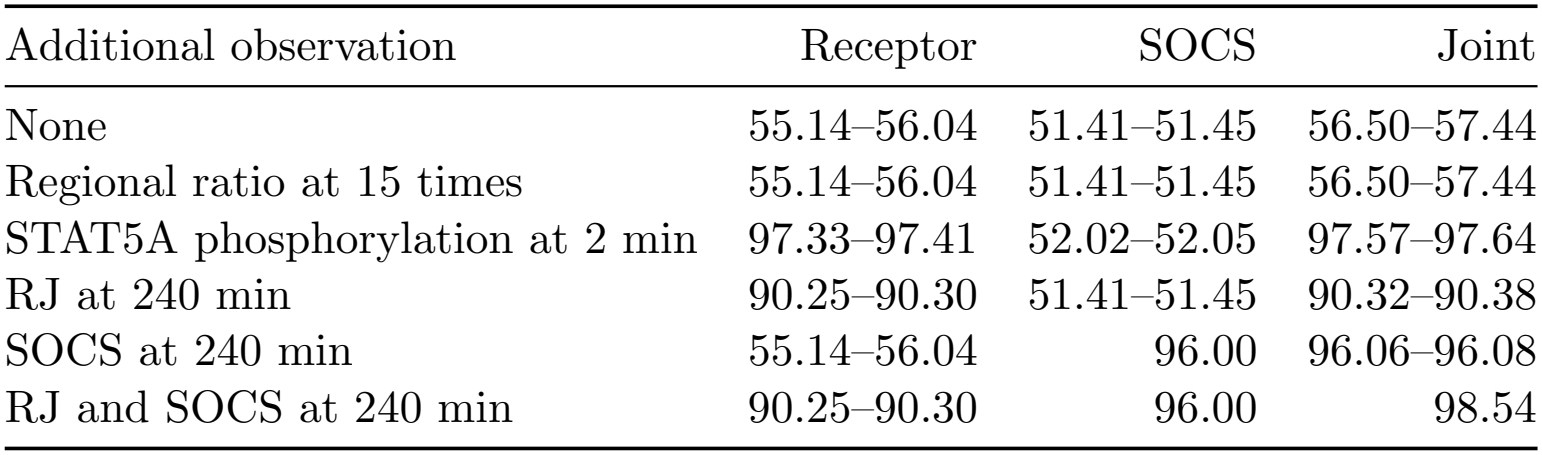
Which additional observation separates each pair of kinetic models? Entries are percentages of correct decisions expected under the specified Gaussian log errors. Ranges span three velocities and two import rates. Each column compares the reference with one alternative. Every row includes the 16-time bulk schedule. Bulk and regional observations have 5% noise. Direct measurements have 20% noise. Values that coincide after rounding are shown once.

The first positive observation in the 16-time schedule occurred at 16 min. By then, changes in receptor activity and dimer production had largely compensated for one another. Because both models started from the same, known receptor activity, adding one measurement of the STAT5A phosphorylation ratio at 2 min increased correct discrimination of the receptor alternative to 97.3–97.4% (Fig. 4a). Averaged over the six combinations of velocity and import, the bulk series alone gave 55.6% correct discrimination. With the additional reading, the probability was 97.4%, 83.6% and 69.4% when the added observation had 5%, 10% and 20% noise, respectively (Fig. 4b). Even 24 additional early readings with 5% noise, covering all three bulk ratios every 2 min from 2 to 16 min, gave only 55.5% correct discrimination for the SOCS alternative. In contrast, adding a single calibrated SOCS measurement at 240 min with 20% noise to the 16-time bulk series raised this probability from about 51% to 96.0%. Measuring RJ at the same time had little effect on this comparison. The predictions depend on the specified alternatives and the assumed error model.

**Figure 4.**
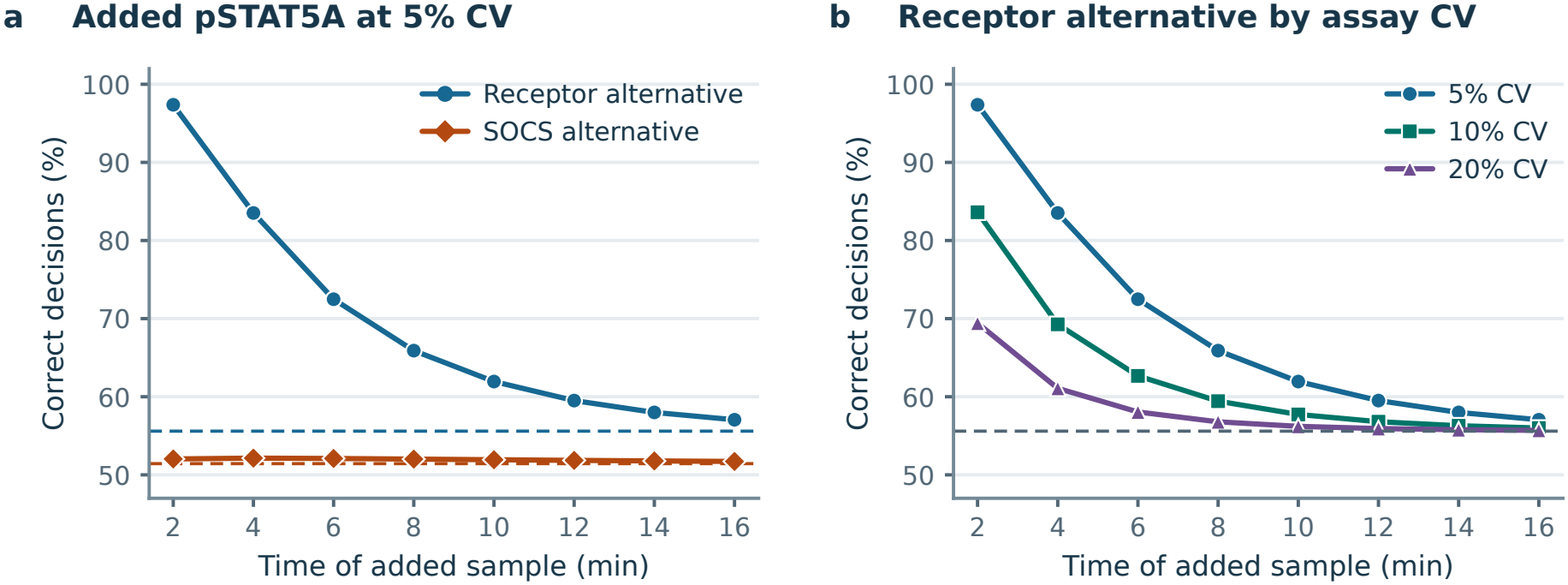
The value of an early phosphorylation measurement depends on the alternative mechanism. (**a**) Probability of choosing the correct model after adding one STAT5A phosphorylation ratio (pSTAT5A) to the 16-time schedule. The added measurement has a coefficient of variation (CV) of 5%. The receptor alternative lowers receptor activation, raises deactivation and raises dimer formation; the SOCS alternative doubles SOCS induction and halves its inhibition coefficient. (**b**) Sensitivity to measurement precision for the receptor alternative. The original bulk ratios retain 5% noise. In both panels, each point averages the analytic probability over six combinations of velocity and import, dashed lines show the bulk-only probabilities, and the point at 16 min represents an independent replicate.

### Near a stable equilibrium, interpolation accuracy does not test extrapolation

We next asked whether perturbations that conserve the two STAT5 totals can grow near equilibrium as feedback strength varies. Across 80 inhibition strengths at each of three velocities and an entry rate of 0.115 per minute, the largest real part of the constrained equilibrium eigenvalues ranged from −0.09829 to −0.08311 per minute. All 240 equilibria were locally stable to perturbations that preserve both STAT5 totals (Supplementary Table S7).

When rate coefficients were perturbed, the difference between the perturbed and reference solutions became nearly constant as both approached steady state. Methods that correct a model toward observed states can therefore report large error reductions within the observed window, so we asked how large a reduction a correction that ignores the dynamics between observations could achieve. A simple linear interpolation of differences at 16 times spanning a 2,400 min window reduced the mean discrepancy by 97.37% across five 5% rate perturbations and three velocities but reduced the peak discrepancy by only 30.17%. The calculation used all ten state amounts, including RJ and SOCS, at each of those times. When the observations were confined to the first half, holding the last correction constant removed essentially all later error, because the true offset had become nearly constant. Letting the correction decay with an arbitrarily chosen 60 min time constant removed only 4.95%, a value fixed by that time constant and the 1,200 min horizon and identical in every case (Supplementary Table S8). Identical agreement within an observed interval can therefore accompany very different extrapolations.

## Discussion

The same three STAT5 ratios performed very differently in two kinds of inference. They constrained the time course of summed nuclear dimers across a wide range of candidate velocities. They gave little indication of which transport process produced that time course. The explanation lies in the local nature of entry. For a given cytoplasmic pool, doubling the fraction of dimers within reach of the nucleus has the same immediate effect on import as doubling the rate at which each of those dimers enters. When spatial redistribution is fast, the observations largely constrain the product of these two factors.

A regional concentration ratio estimates the missing fraction. If the inner region occupies a share *g* of the cytoplasmic volume and its mean dimer concentration is *H* times that in the remaining region, then the inner share of all cytoplasmic dimers is *gH/*(1 − *g* + *gH*). This identity requires no assumption about the process that created the gradient. Inferring a velocity from that share requires additional assumptions. Even for the simple transport law studied here, doubling the assumed diffusivity approximately doubled the fitted speed. An independent measurement of dimer mobility would be important if the aim were to estimate directed motion.

The distinction also affects model choice. A compartment model with a fitted effective rate may suffice to interpolate total nuclear abundance within a single experimental condition. Transferring the fitted rate to a condition with altered intracellular transport assumes that the fraction available for import remains unchanged. An informative test would measure the regional ratio and nuclear accumulation together across conditions and ask whether one local entry rate predicts nuclear accumulation in every condition after accounting for changes in occupancy. If no single rate suffices, slow mixing, altered entry kinetics and changes in nuclear retention would each warrant examination. The interpolation control adds a related caution. Near a stable equilibrium, interpolating observed differences removed most of the mean error within the observed window, so a large in-window error reduction says little about whether a model captures the dynamics or can extrapolate (Supplementary Table S8).

The feedback examples illustrate why a high correlation can give false reassurance about hidden quantities. Under the specified kinetics, the mean nuclear dimer concentration drives SOCS synthesis. If that input, the production coefficient and the loss coefficient are known, little freedom remains in the predicted SOCS trajectory. When the production coefficient is unknown, approximately doubling the amount of inhibitor can preserve receptor dynamics if each unit of inhibitor has half the effect. The absolute amount is then uncertain even though the time courses agree closely in shape. A calibrated measurement can break this particular compensation. An assay with an unknown multiplicative scale could leave it intact.

The receptor example offers a different opportunity. Both simulations start with the same receptor activity. The compensating increase in dimer production therefore affects the initial response before the receptor approaches its lower activity. A measurement during this interval can reveal a difference that is nearly absent at later times. We selected 2 min, the earliest time examined, after comparing the candidate times. The value of this measurement depends on stimulus synchronization, the precision achieved at low phosphorylation and, above all, the assumed initial state. The receptor alternative is an exact rescaling of the reference model: had it started with 0.6 times the reference receptor activity, or had both models started with no receptor activity, every STAT5 readout would have been identical at all times. The same holds for the SOCS alternative with twice the initial SOCS level or with no initial SOCS. The early gain therefore rests entirely on the assumption that both models start from the same, known receptor activity. A prospective test would estimate early measurement variability independently, choose the time using those estimates and evaluate the predictions in a separate series. The percentages in Table 2 assume two fully specified models. Refitting nuisance parameters, allowing additional mechanisms or introducing shared assay errors could make the alternatives harder to distinguish.

The simulations isolate a transport mechanism in a spherical cell under sustained stimulation. The drift is a prescribed radial bias shared by the three dimer species. Binding, spatially varying diffusivity and heterogeneous reaction sites could also produce gradients. Entry acts throughout the inner region rather than as a flux across the nuclear envelope. A regional readout would have to resolve adjacent layers only 0.75 *µ*m thick, distinguish cytoplasmic dimers from other STAT5 pools and account for unequal volumes. The model omits shuttling of latent STAT5, explicit nuclear retention [3], transcriptional delays and the distinct feedback regulators observed in erythroid progenitor cells [4]. SOCS represents a single effective inhibitor. All numerical values are conditional on this model and its parameter ranges.

The conditions of the recovery tests limit how widely the results apply. The generating equations were known, the principal fits varied only two parameters and the synthetic series came from three velocities at one import rate. These conditions differ from those of the earlier study, in which a neural network estimated 21 rate multipliers from the same three ratios at a much faster homodimer import rate and did not recover the withheld receptor and inhibitor trajectories. The two results are compatible: when the reaction coefficients are supplied, the ratios constrain the hidden trajectories, whereas compensating coefficient changes leave the ratios almost unchanged but alter hidden amplitudes (Supplementary Table S5). The imposed velocity bounds and grid affect the reported errors, especially when residuals are nearly flat. Fits including the regional ratio reached the smallest attainable error, 2 *µ*m/min, for the moving targets in 43 of 60 trials at 5% noise. The local sensitivity analysis and explicit alternatives illustrate ambiguity in a larger parameter space. With the initial state fixed and known, neither establishes structural nonidentifiability; if the initial receptor activity and SOCS level were unknown, no STAT5 measurement could distinguish the explicit alternatives from the reference.

Theory could also narrow the parameter ranges on which these conclusions depend. In condensed-matter physics, first-principles and quantum many-body calculations supply or constrain quantities that enter binding and transport equations, such as hydrogen adsorption strengths in alloy monolayers [13] and pairing gaps in SrTiO_3_-based systems [14,15]. For proteins, hydrodynamic calculations from atomic structures predict translational diffusion coefficients in solution [16], molecular dynamics simulations have reconstructed a complete enzyme–inhibitor binding process and estimated its rate constants [17], and combined quantum-mechanical and molecular-mechanical methods are used to model chemical reactions in enzymes [18]. Analogous calculations could supply prior ranges for the dimer diffusivity and for some of the kinetic coefficients that were fixed in this study. Such estimates would still require calibration. Rate constants calculated from computed energy barriers are exponentially sensitive to errors in those barriers. Diffusion in cytoplasm can also be markedly slower than in dilute solution: green fluorescent protein diffused about three times more slowly in the cytoplasm of cultured cells than in saline [19]. A few measurements, selected with criteria such as those used here, could then test whether the theoretical estimates are adequate before they are used for prediction.

In summary, an experiment can be planned around the specific prediction on which competing mechanisms disagree. In these simulations, spatial contrast helped distinguish arrival from entry, early phosphorylation helped distinguish receptor kinetics when both models started from the same, known receptor activity, and a calibrated inhibitor measurement constrained feedback amplitude. The most informative addition depended on the uncertainty that remained after fitting the bulk time course.

## Methods

### Reaction and transport model

We used a synthetic two-isoform model motivated by quantitative studies of STAT5 phosphorylation and shuttling [1, 2]. The reaction coefficients were those of the two-compartment model of the earlier study. There, the base rates for phosphorylation and for nuclear import and export were close to values fitted by Boehm et al. [2]; here, those import and export rates enter only the fast-entry coefficients of Supplementary Table S1. We had set the dephosphorylation, receptor and SOCS base rates in that study, and all base rates were multiplied by scale factors that the earlier study’s multi-stage physics-informed neural network estimated from simulated trajectories. We held these values fixed as benchmark coefficients and estimated none of them from experimental data. The Supplementary Methods and Supplementary Tables S1 and S2 give the equations, parameter values and numerical checks. Concentrations are expressed in units of the common initial concentration of the two monomers. The cytoplasm extended from radius 3.5 to 5 *µ*m. Active receptor–JAK complexes in the outer half of this radial interval promoted dimer formation. The mean nuclear dimer concentration drove production of a diffusible inhibitor of receptor activity. Receptor activity initially equaled one in the outer region and zero elsewhere. Initial SOCS was 0.02 throughout, and the dimer pools were empty.

For a dimer of concentration *x* the outward radial flux was *vx* − *D ∂x/∂r*. Both cytoplasmic boundaries had zero net transport flux. Dimer diffusivity was 180 *µ*m^2^/min unless otherwise specified. Monomers and SOCS diffused at 480 *µ*m^2^/min without drift. We implemented nuclear entry as a first-order sink in the inner region with a matching gain in the corresponding nuclear pool. Nuclear loss returned monomers to that region. In computing isoform totals, we counted homodimers twice for their own isoform and heterodimers once for each isoform, in both compartments. We tracked production and removal separately for receptor activity and SOCS.

### Numerical solution and compartment comparison

We used an exponentially fitted finite-volume flux [20] with equal and opposite contributions at each shared face. On the three-dimensional Cartesian grid we applied local reactions, entry, return and implicit transport in sequence (first-order operator splitting). A second implementation used spherical shells with exact volumes. The shell solver used for fitting combined implicit transport and explicit reactions in a second-order implicit–explicit multistep scheme [21], using a second-order backward differentiation formula after an Euler start (Supplementary Methods). We checked both implementations under spatial and temporal refinement and used a separate adaptive solver for coupled radial equations. The largest deviations of either normalized STAT5 total were below 2.2×10^−9^ in the Cartesian calculations, below 1.3×10^−12^ in data generation and fitting, and below 7×10^−12^ in all radial calculations, including the refinement runs (Supplementary Table S2). No step restored totals by rescaling or clipping the states. Calculations used Python 3.13.9 with NumPy 2.1.3, SciPy 1.15.3 for adaptive implicit integration and bounded scalar minimization, Numba 0.61.0, pandas 2.2.3 and scikit-learn 1.6.1 for the neural regressors.

For the reference compartment comparison we used a shared local entry rate of 0.107 per minute. Because *k* acts only in the inner region, which holds a share *g* = 0.413 of the cytoplasmic volume, the equivalent whole-cytoplasm import rate at zero drift is *gk ≈* 0.044 per minute. We multiplied the formation terms by the outer volume share. For import we multiplied the local rate either by the inner volume share or by *f*_*v*_, the integral of *r*^2^ exp(*vr/D*) over the inner interval divided by its integral over the full cytoplasmic interval. The latter expression follows from setting passive radial flux to zero and weighting by shell volume. We used the corresponding discrete weights on each grid. We compared the sum of the three nuclear dimer amounts at 241 integer minutes from 0 to 240. For the Cartesian comparisons, as in the earlier study, compartment-model values at these minutes were linearly interpolated from 240 evenly spaced outputs (Supplementary Methods). Relative trajectory error was the Euclidean norm of the difference divided by the norm of the reference, reported as a percentage.

### Synthetic data and fitting

We generated 48-shell trajectories with a 0.025 min step, a common entry rate of 0.115 per minute and velocities of −50, 0 and 50 *µ*m/min. We converted cytoplasmic species amounts to three percentage signals using the observation functions and fixed isoform detection coefficient (*h* = 0.107) of Boehm et al. [2] (Supplementary Methods, “Simulated measurements and parameter fitting”). The optional regional ratio used the sum of all three dimer concentrations in each region. Sampling schedules contained 6, 16 or 40 times evenly spaced to the nearest 2 min over 240 min. We excluded time zero from log fits because phosphorylation was zero and the regional ratio was undefined.

For each velocity and schedule we used one noiseless series and ten replicates at each of 5% and 20% measurement variation. We added independent Gaussian errors with zero mean and standard deviation 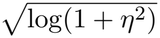 to the natural logarithms of the observations, where *η* is the coefficient of variation. Common measurements shared the same draws across designs. We fitted all 189 series under each of three primary designs (Table 1). At each candidate velocity from −120 to 120 *µ*m/min in steps of 4 *µ*m/min, we minimized mean squared log residuals over import rates from 0.05 to 0.18 per minute, including both endpoints. The fixed-velocity design used only zero. Fitting used 12 shells and a 0.1 min step. We compared predicted trajectories with clean values at nonsampled times on the 2 min grid. These times fall within the observation window. We also trained supervised neural regressors to estimate both parameters from the 16-time schedules and solved the same transport equations for each prediction (Supplementary Table S4).

### Testing alternative explanations

We scored the two hidden signals by averaging their Pearson correlations with the reference trajectories at sampled times and by calculating separate relative trajectory errors at nonsampled times. For the observed ratios we divided the root mean squared error of each channel by its clean range at nonsampled times and averaged the three values. For the receptor alternative we multiplied the activation coefficient by 0.6, added the difference to the deactivation coefficient and divided all three dimer formation coefficients by 0.6. For the SOCS alternative we doubled induction and halved inhibition. We also applied the changes jointly (Supplementary Table S5). Each comparison held the initial state and transport fixed and crossed the three velocities with both entry rates. Local information matrices used derivatives of log measurements with respect to log kinetic coefficients and scaled velocity. We varied the numerical differentiation step to assess which eigenvalues could be resolved (Supplementary Table S6).

### Measurement design and statistical analysis

We summarized paired fits using medians and interquartile ranges over the specified velocities, schedules and noise realizations. These are simulations of measurement error for fixed inputs. The counts do not represent independent cells. We reported descriptive error statistics and model-based decision probabilities throughout. No null-hypothesis tests were performed.

To compare designs we gave the reference and each alternative equal prior probability and equal costs for both errors. For log predictions *µ*_0*j*_, *µ*_1*j*_ and independent errors of known standard deviation *σ*_*j*_, the squared distance was *d*^2^ = Σ_*j*_ [(*µ*_1*j*_ −*µ*_0*j*_)*/σ*_*j*_]^2^. Projecting the standardized observations onto the line joining the two predictions gives two unit-variance normal distributions separated by *d*. The midpoint decision rule therefore chooses correctly with probability Φ(*d/*2), where Φ is the standard normal cumulative distribution function. We held all parameters fixed during this calculation. We added one measurement at a time, at each even minute from 2 through 16 min. When a time was already observed, we treated the new reading as an independent replicate. Bulk and regional readouts had 5% variation. We varied the precision of additional measurements independently. Direct measurements at 240 min used the mean cytoplasmic receptor activity or inhibitor abundance on the common model scale. Ranges describe variation across the six combinations of velocity and import rate. In 21 numerical checks using 100,000 simulated decisions each, the simulated probabilities differed from the analytic values by less than 0.25 percentage point. Doubling the shell count and halving the time step changed the early measurement probabilities by less than 0.003 percentage point.

### Equilibrium stability and trajectory interpolation

To test stability, we varied the receptor inhibition coefficient over 80 evenly spaced multiples of its reference value from 0.2 to 8 at each velocity. We integrated to 4,800 min and restricted the equilibrium Jacobian to perturbations preserving both STAT5 totals. We used the largest real part of the resulting eigenvalues to assess local stability. Separately, we increased one of five rate groups at a time (all three formation coefficients, SOCS inhibition, receptor activation, SOCS induction or both nuclear homodimer dephosphorylation coefficients) by 5% or 20% and interpolated the difference from the reference trajectory at 8, 16, 32 or 64 approximately equally spaced observations of all ten amounts. We measured the reduction in the sum (mean reduction) and in the maximum (peak reduction) of Euclidean distances over time relative to the uncorrected trajectory. We report 5% increases; with 20% increases the entries of Supplementary Table S8 changed by less than 0.01 percentage point, except the peak reductions, which changed by less than 0.3 percentage point. For observations confined to the first half, we either held the last correction fixed or allowed it to decay exponentially with a 60 min time constant (Supplementary Methods).

### Code availability

Supplementary Data 1 contains the Python source code, numerical inputs, package versions, random seeds, test suite, and commands for generating the tables and figures. The code is distributed under the MIT license. It runs on a CPU without external data services or pretrained model files.

### Use of artificial intelligence tools

Grok 4.1 (xAI) and Claude (Anthropic) assisted with language editing and consistency checks in an earlier draft. Codex (OpenAI) assisted with study design, software development, numerical analysis, plotting code, drafting and consistency checks. Claude Opus 5.5 (Anthropic) assisted with a pre-submission check of this version, including the text, references, Supplementary Information and code outputs, with the resulting corrections and with drafting the Discussion paragraph on theoretical parameter estimates. The figures use numerical simulation outputs. The cell schematic was drawn with geometric primitives in the plotting code. The authors reviewed and verified all AI-assisted text, code, and analyses and take full responsibility for the content.

## Data availability

All observations in this study were simulated. Supplementary Data 1 includes the reference inputs, individual fit results, measurement comparisons and numerical checks in machine-readable form. Five input files in Supplementary Data 1, held in its two folders named inputs, contain values copied unchanged from outputs of the earlier, unpublished study. Four serve as numerical comparators, and one supplies input values for a software test that is not reported in this Article. Supplementary Data 2 contains the 38 result tables of Supplementary Data 1 in a workbook. The Supplementary Information file gives the full model and numerical methods.

## Acknowledgements

The figures and cell schematic were generated for this study using Matplotlib 3.10.0 and the scripts supplied in Supplementary Data 1.

## Author contributions

Jie Deng wrote and revised the draft, conceived the study, conducted the investigation, and performed the formal analysis. Xing Yang developed the methodology and software, validated the calculations and prepared the visualizations. Xinyu Zhang and Xuchang Zhang wrote the original draft. All four authors contributed to reviewing and editing the manuscript.

